# cdot: resolving as many real-world HGVS strings as possible

**DOI:** 10.64898/2026.12.27.777047

**Authors:** David M Lawrence, Emma Tudini, James Andrews, Thomas Litster, Chung Hoow Kok, Amanda B Spurdle, Hamish S Scott

## Abstract

**Motivation:** Clinical labs typically report variants using c.HGVS strings, which use a transcript version as the reference sequence. Versions are replaced over time, leaving a large proportion of historical clinical data recorded against legacy versions.

Existing transcript resources such as the Universal Transcript Archive (UTA) and VariantValidator’s VVTA are incomplete, so valid HGVS strings can fail to resolve.

Many real-world strings are invalid: users of our production systems regularly entered malformed HGVS strings.

**Results:** We introduce cdot, a Python library and transcript data resource which complements existing HGVS libraries by providing them with more transcript versions, and cleaning invalid HGVS strings.

We provide 2.4M transcript/genome alignments from 35 RefSeq GFF3s and 41 Ensembl GTFs, which is 6.2x the size of UTA. We validated this against 3.3M historical ClinVar submissions (75.1% using versions no longer current). cdot matched ClinVar for 99.8% vs UTA’s 82.3% and VVTA 99.5%. cdot REST was 1,139x faster than the public UTA.

cdot’s automated cleaning of free text HGVS entered by users in a search box improved parsing from 92.2% to 97.6%.

**Availability and Implementation:** https://github.com/SACGF/cdot; `pip install cdot`; MIT licence, archived at https://doi.org/10.5281/zenodo.25705287. Data files (JSON.gz) are published under CC0 on the GitHub releases page; a REST API is served at cdotlib.org.

## Introduction

Human Genome Variation Society (HGVS) nomenclature is the clinical standard for describing genetic variants [1,2]. The c. form uses a transcript version as the reference sequence (`NM_000492.4(CFTR):c.1521_1523del`). Transcript accessions and sequences are maintained by RefSeq and Ensembl, who align them to genomes and provide releases as GTF/ GFF files. A new transcript version indicates a sequence change, which may affect coding sequence (CDS) position or where the exons align to a genome. The c. form is typically the preferred form for reporting variants in clinical genetics as it provides context such as whether the variant is coding, intronic or in an untranslated region (UTR), and is genome build independent. High-throughput sequencing is typically mapped to a genome, so conversion between c. and g. coordinates for a particular build is necessary.

The 2 most popular Python HGVS libraries (code used by other programs to parse HGVS strings and convert between c. and g. coordinates) by GitHub stars and PyPI downloads are biocommons hgvs [3] (actively maintained) and PyHGVS [4] (last updated in 2020). biocommons hgvs abstracts transcript data retrieval inside the data provider interface, which has become a standard adopted by a number of other tools, including VariantValidator [5] and MaveDB [6]. We found 10 public GitHub repositories that implement this interface via a search, so this is a lower bound. PyHGVS does not use this interface, and provides its own simple data structures.

The default implementation of the biocommons hgvs data provider is the Universal Transcript Archive (UTA) [7], which stores its transcript version alignments in a Postgres database. Adding new transcripts is a complex manual process that typically only ingests one new release at a time, so some historical releases are not present.

UTA’s use as the default for biocommons hgvs demonstrates it is an excellent resource, though the implementation has a number of drawbacks. Ensembl transcripts (widely used in Europe) are stored in UTA without versions, so cannot be safely used for HGVS resolution. The total number of transcript alignments usable for HGVS resolution is 391,352 (uta_20241220). A drawback of a Postgres database is that setting up a local instance requires systems administration capability. Many workplaces, clinical labs and hospitals firewall off all connections other than HTTPS, which means that they are unable to connect to the public Postgres instance. The protocol for communication with UTA requires several round trips to perform the conversion, and the performance for the remote public server is 11.0 seconds per HGVS string (see Results).

There are many transcript versions which have no official alignments released for a genome build. RefSeq and Ensembl only provide new transcript version alignments to the current builds, meaning many older, obsolete transcript versions lack alignments to modern reference genomes. The last GRCh37 alignments from RefSeq were in 2022 and Ensembl in 2016. NCBI released historical alignments (RS_2024_08 and RS_2026_11) and daily knownrefseq_alignments until February 2024, but they are incomplete. Some RefSeq transcript versions are also only placed on patch / alt scaffolds where they have the best alignments, but not to the transcript’s locus on the main chromosomal contigs.

Labs may have a need for these missing alignments, for instance to use the same transcript after a liftover, or resolve historical c.HGVS from one build onto another. A small fraction (2,058, 0.1%) of ClinVar submissions were against transcript version/genome build combinations with no official release, so cannot be resolved without them.

VVTA is VariantValidator’s extension of UTA with 670,239 alignments, including 195,857 versioned Ensembl GRCh38 transcripts. It is the same Postgres database and schema, so can be substituted for UTA as a data provider for biocommons hgvs, and has the same performance and local setup limitations. Of its own alignments, 249 were transcript versions that NCBI only placed on a scaffold which VariantValidator aligned to chromosomes.

Most of the authors work on the Australian Genomics Shariant project [8], the goal of which is to collect variant classifications from different labs. We found the most common form that these variants were stored in was HGVS, but they came from dozens of different systems: multiple commercial and custom systems, as well as spreadsheets. These records were up to 15 years old, and frequently c.HGVS was the only form available. Thus, resolving historical HGVS was one of the most critical problems in Shariant.

Users of our systems can enter HGVS strings into a search box to find variants or classifications. We found these were regularly invalid in ways suggesting they were typed by hand or had been copy-pasted incorrectly. Mutalyzer, an HGVS validation web application, also reports errors: from its 26 million unique descriptions submitted over 5 years, only half were correct, 7% had errors that could be fixed, and 41% had errors that they could not fix [9]. Errors are also found in curated databases: of over 11,000 variants checked in 3 mutation databases, 87%, 25% and 38% were error-free [10].

cdot is a Python library and transcript data resource, split out of the Shariant project, designed to address this: valid HGVS strings can fail to resolve (transcript versions unavailable) and many real-world strings are invalid. cdot does not perform its own HGVS resolution, but instead extends existing libraries, by providing transcript resources or as a cleaning pre-processor. cdot reads the official GFF or GTF releases from RefSeq and Ensembl as well as produces additional alignments with splign [11], then converts them into a widely supported JSON format. Almost all programming languages have JSON libraries that have been highly optimized. JSON is also the standard format for transferring data across the internet via a REST server, which we provide at cdotlib.org. This allows access through most workplace firewalls, which typically permit web traffic. We provide our cleaning library, which fixes many common mistakes and returns a record of what fixes were made.

Shariant needed to lift over variant classifications between genome builds then re-generate the c.HGVS. As not all transcript versions were officially released in all builds, we attempted to find the nearest transcript version available for that build that had the same exonic structure and was safe to substitute (opt-in and flagged). We evaluate version substitution safety and our flag’s performance by substituting consecutive versions, and recording whether coordinates change.

We validate and benchmark cdot by comparing it against UTA and VVTA on ClinVar [12] 2026-12 VCV XML, which records the original transcript version that was submitted by the lab at the time, giving a historical test record. We measure performance in HGVS resolved per second and the number resolved. To test the HGVS string cleaning and fixes, we take public ClinVar data and then synthetically modify it to match the problems we found in the invalid HGVS strings from our own private search corpus, and we compare our fixes to other tools, including LOVD [13], VariantValidator and Mutalyzer.

## Methods

### Data sources and generation

cdot data collection works via a Snakemake [14] pipeline downloading all of the official RefSeq GFF3 [15] and Ensembl GTF [16] releases for GRCh37, GRCh38, and T2T-CHM13v2.0 (T2T) [17] (Figure 1A). We also produce our own alignments to genome builds or main chromosomes that were never in the official releases. We also provide a cdot download which includes all of the historical releases RefSeq or Ensembl have made for a particular genome build. The merged historical cdot releases are created using our alignments first, NCBI’s archived knownrefseq_alignments files, then official releases chronologically, so official and more recent releases will overwrite any custom or older alignments with a newer copy, which contains corrections or new information such as alignment gaps. Updating a data release involves adding a new GTF/GFF to a YAML file then triggering a workflow on GitHub.

**Figure 1.**
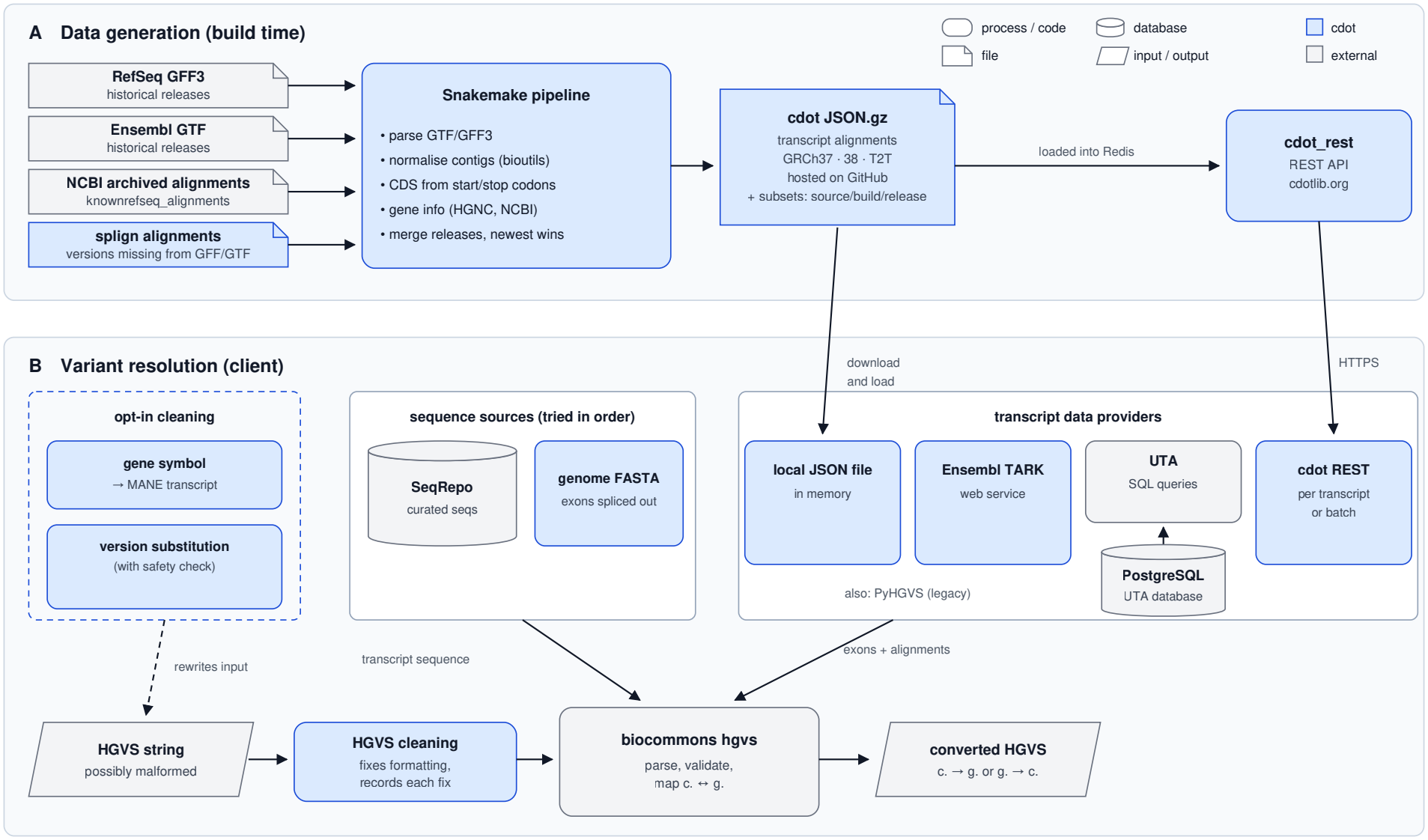
cdot architecture and data flow. **(A)** The Snakemake pipeline merges RefSeq GFF3 and Ensembl GTF releases, NCBI’s archived alignments and our own splign alignments (preferring official releases). The JSON.gz files are released on GitHub and loaded by the REST server at cdotlib.org. **(B)** `clean_hgvs_with_transcripts()` pre-processes a string before passing to biocommons hgvs, which resolves it using transcripts from a cdot data provider (local JSON, REST or Ensembl TARK) using sequences from SeqRepo or genome FASTA. Opt in cleaning can map a gene symbol to MANE transcript or perform transcript version substitution.

### JSON format

The JSON format has one entry per transcript version with build-specific alignment data in a `genome_builds` dictionary keyed by build, so you can return multiple builds (as cdotlib.org does) by adding more entries. We copy tags from the original GFF or GTF, such as MANE (Matched Annotation from NCBI and EMBL-EBI) Select, MANE Plus Clinical [18,19], RefSeq Select, and Ensembl canonical. We include a top-level `schema_version`, which can be used to check what information it contains and whether it can be parsed by older clients (Supplementary Methods).

### String cleaning

For cleaning HGVS strings, we provide a function `clean_hgvs_with_transcripts()`. Calling the function with an HGVS string returns the repaired string plus a list of fixes applied. Some examples include whitespace (`NM_000059.4: c.68del`), quoting (`“NM_000059.4:c.68del”`), double dots (`NM_000059..4`), uppercase (`C.68DEL`), lowercase (`c.123delg`), and the swapped gene and transcript (`BRCA2(NM_000059.4)` → `NM_000059.4(BRCA2)`) (Supplementary Methods). Passing a data provider to `clean_hgvs_with_transcripts()` provides transcripts and can fix additional errors, such as a dropped accession prefix (`000059.4:c.68del` → `NM_000059.4:c.68del`). It only does this when exactly one candidate is possible. Another conversion that requires transcripts and a genome build is converting a gene HGVS string, such as `BRCA2:c.68_69del`, to a transcript version, by substituting the MANE transcript. All string modifications return an accompanying `HGVSFix`, which has severity, code, and before/after, so the user has visibility on what operations were performed. What cannot be fixed is flagged as an error. The pure string conversion function is exposed as `clean_hgvs()`, which does not load any data. It is called by `clean_hgvs_with_transcripts()`.

### Version substitution

When the requested transcript version is not available, `clean_hgvs_with_transcripts()` offers the ability to substitute another version. This can be dangerous, which is why it is off by default. We quantify the safety of this at scale, and propose checks to reduce the risk of doing so. The function accepts a parameter `version_fallback`, where the caller sets the resolution strategy, such as trying higher versions then lower, closest or the latest. The version substitution safety check ensures the original and substituted transcript versions have an identical CDS structure, alignment gaps (5’ to the variant, as only these affect conversion), UTR lengths (UTR variants) and contig/position on the same genome build (Supplementary Methods). The CDS structure is almost always the same on every build, so the two versions can be compared even when one of them is not aligned or not available for the requested genome build. The string is left unchanged if the version substitution is unsafe, and a `HGVSFix` error is returned. It is possible to override this to return a changed string and a warning that the coordinates may have moved.

### Access and client libraries

cdot implements a biocommons hgvs data provider, so it can be swapped in to load the cdot transcript versions (Figure 1B). We provide 3 providers: `JSONDataProvider`, which loads the gzipped JSON into memory; `RESTDataProvider`, which makes network calls to cdotlib.org (it also has a prefetch, which batches them into more efficient calls); and `EnsemblTarkDataProvider`, which reads from Ensembl’s official transcript archive, TARK. We also provide transcripts to PyHGVS. biocommons uses the `SeqFetcher` interface for sequence retrieval and provides a SeqRepo [20] implementation. cdot implements a `SeqFetcher` (`FastaSeqFetcher`) that can load a local FASTA file, which pulls out the exon sequences and pastes them together to make a transcript. This works for Ensembl transcripts, which exactly match the genome, but is not guaranteed to be safe for RefSeq, where the transcript reference and the genome reference have gaps (GRCh37: 6.2%, GRCh38: 2.4%) and mismatches. cdot data records transcript/genome mismatches from the original GTF/GFF or our own splign alignments. `FastaSeqFetcher` gives a warning on first use of this transcript by default, which can be configured by the user to raise an error. We also provide `ChainedSeqFetcher`, which can be configured with other `SeqFetcher`s and take the first that succeeds. This can be used to prefer SeqRepo sequences when available, and fall back on the FASTA file.

### Evaluation

Results from this paper that involve public data can be reproduced from a pipeline in the cdot repository (`paper/scripts`, described in the Supplementary Methods). We used cdot code version 0.3.0, data release 0.2.42, biocommons hgvs 1.5.7, latest UTA uta_20241220 and VVTA vvta_2025_02 (the version VariantValidator’s production site runs).

For HGVS resolution, we used ClinVar 2026-12 (GRCh38 coordinate version) and the VCV XML as historical data, which contain the original c.HGVS with the transcript versions provided by labs at submission time. This is not available in the ClinVar variant summary file which provides a “preferred name” using current transcript versions. We scored converting c.HGVS (without cleaning or version substitution) to genomic coordinates against ClinVar’s own genomic coordinate (CHROM/POS/REF/ALT). The HGVS sent from clinical labs into Shariant (37,270 unique HGVS strings, with 3,763 distinct transcripts, of which 1,687 had more than 1 version) were also used as a benchmark.

For a performance benchmark, we ran 500 ClinVar pairs (a c.HGVS and its genomic coordinate) through the cdot local JSON, REST and the UTA local. We did not benchmark VVTA performance as it is the same Postgres database, with some extra alignments. We ran only 25 pairs on the public UTA instance for performance reasons. For the internet servers, the round trip between client and server takes part of the time, and will vary based on location. The client and cdotlib.org are in the ARDC Nectar Research Cloud in Adelaide (routed through Cloudflare), while UTA is in AWS us-west-2. The HGVS engine and sequence source were held consistent between runs. Benchmarks were taken after an untimed run to warm the OS cache and file systems, with the SeqRepo file descriptor cache enabled. biocommons hgvs internally caches transcripts, so this measures retrieving each transcript once. The initial JSON load and HGVS resolution timings were recorded separately.

We also called public HGVS resolution REST services: VariantValidator [5], Mutalyzer [9] and the ClinGen Allele Registry [21] on 2026-12-15. To test transcript version support and resolution accuracy, we sent a random sample of 1,000 historical ClinVar VCV XML records (c.HGVS as submitted by the lab) one request at a time, and scored the returned GRCh38 description against ClinVar’s genomic coordinate.

We benchmarked the 1,000 requests above reporting median time per request, and batches (10 per request for VariantValidator, and ClinGen as a single bulk request) with 5 replicates of a different 75 pairs each. Each pair was sent only once, to avoid caching. Mutalyzer only returns genomic coordinates when the input names one, so we provided the contig used by ClinVar (eg `NC_000007.14(NM_021930.4):c.708A>G`).

We used 2 data sets to test cleaning functionality: our own private search corpus, which is 37,491 queries, and the 1,000 unique public ClinVar strings (500 from RefSeq, 500 from Ensembl) with synthetically injected errors, 3,419 cases in total. The synthetic data was also run on third-party cleaners LOVD, VariantValidator, and Mutalyzer (VariantValidator and Mutalyzer using their public APIs on 2026-12-10 and 2026-12-24). The invalid HGVS from production searches, used as examples of real-world data cleaning, are private because they contain clinical information. We have provided aggregate counts which are included in the repository. We measure only whether the HGVS could be parsed without error, as there was no correct coordinate to validate against.

We checked transcript version substitution safety by comparing consecutive versions of 104,489 RefSeq and 164,827 Ensembl GRCh38 transcripts.

## Results

### Transcript coverage

Subsequent counts refer to alignments, defined as a specific transcript version aligned to a particular genome build. cdot contains 2,417,798 total alignments, compared with 391,352 in the latest UTA release (2024), 6.2 times as many. This reflects the inclusion of all archived RefSeq releases, Ensembl transcript versions (UTA includes only unversioned Ensembl transcripts), and systematically generated alignments for transcript version and build combinations not available in official releases.

Considering only RefSeq alignments to GRCh37 and GRCh38, cdot provides 798,318 compared with 302,226 in UTA (2.6x as many) and 327,263 in VVTA (2.4x as many). VVTA also generates alignments independently. Comparison of exon and gap structures showed that 92.5% of the 347 VVTA alignments that we also generated agreed with cdot.

GRCh38 has had many releases since 2014, resulting in substantial turnover in RefSeq transcript versions. Of the 539,651 RefSeq GRCh38 transcript versions in official releases, just over a third are included in the latest release (Table 1). Ensembl GRCh38 alone contributes a further 872,315 transcript versions, while the inclusion of the T2T reference adds 532,978 alignments.

**Table 1.** cdot alignments by source/build. Alignments are counted once, against the original source. NCBI archived and cdot (splign) columns are for alignments missing from the official releases.

| **Source** | **Genome build** | **Number of releases** | **Alignments** | **Latest release / official releases** | **NCBI archived** | **cdot (splign)** |
|---|---|---|---|---|---|---|
| RefSeq | GRCh37 | 8 | 184,143 | 90,552 (49%) | 59,516 | 4,775 |
| RefSeq | GRCh38 | 21 | 539,651 | 186,753 (35%) | 9,527 | 706 |
| RefSeq | T2T-CHM13v2.0 | 6 | 188,513 | 180,794 (96%) |  | 105,976 |
| Ensembl | GRCh37 | 3 | 214,187 | 214,187 (100%) |  |  |
| Ensembl | GRCh38 | 36 | 872,315 | 646,577 (74%) |  |  |
| Ensembl | T2T-CHM13v2.0 | 2 | 238,489 | 236,651 (99%) |  |  |
| Total alignments |  |  | 2,417,798 |  |  |  |
| Distinct transcript versions |  |  | 1,900,239 |  |  |  |

**Table 2.** Throughput by data provider: median (interquartile range, IQR) HGVS/s with 5 replicates of the identical 500-pair ClinVar set with consistent engine and sequence layer (Methods). cdot and local UTA measured on 2026-12-23. Public UTA used the first 25 pairs, and is the median (IQR) of 7 runs from 2026-11-03 to 2026-12-22; web services were timed on new pairs to avoid potential caching issues (Methods, measured on 2026-12-15).

| **Configuration** | **Throughput (HGVS/s), median (IQR)** |
|---|---|
| UTA: public remote database | 0.09 (0.09–0.12) |
| Mutalyzer: public REST API | 0.74 (0.63–0.94) |
| VariantValidator: public REST API | 0.90 (0.82–0.92) |
| VariantValidator: public REST API (batches of 10) | 3.32 (2.59–3.72) |
| ClinGen Allele Registry: public REST API | 3.55 (3.48–3.62) |
| ClinGen Allele Registry: public REST API (one bulk request) | 62.5 (44.7–80.5) |
| UTA: local Postgres | 186 (186–186) |
| cdot REST (one request per transcript) | 104 (103–106) |
| cdot REST (one batch prefetch(), timed with the pairs) | 576 (562–579) |
| cdot local JSON | 744 (730–747) |

### ClinVar and clinical resolution accuracy

As a test of resolving c.HGVS to genomic coordinates, we used ClinVar (2026-12) variant summary (4,606,053 pairs, almost all RefSeq). This is an end to end test of reading GTF/GFFs, converting to JSON then providing them to the biocommons hgvs library and ensuring we have the same result as NCBI. cdot was able to resolve 99.5%, and 99.95% of those that resolved matched ClinVar’s provided genomic (VCF) coordinates. The 0.05% that resolved to a different coordinate than ClinVar were mostly differences in indel representation (Supplementary Table S1).

ClinVar regularly releases new VCV XMLs which contain historical submissions (of which 75.1% used non-current transcript versions). We used these 3,342,690 unique pairs as a historical test. cdot had all but 4 of the non-current transcript versions used (UTA: 76.6%, VVTA: 99.9%) and matched 99.8% of provided genomic coordinates (UTA: 82.3%, VVTA: 99.5%, see Supplementary Results for submissions by date range). On a random sample of 1,000 pairs (cdot: 100.0%, UTA: 82.6%, VVTA: 99.8%), VariantValidator matched 99.8%, the ClinGen Allele Registry 87.0% and Mutalyzer 78.3%, with most of the failures being non-current versions (ClinGen: 100%, Mutalyzer: 99%). From our own Shariant historical submissions from Australian clinical labs cdot resolved 99.6% vs UTA 93.7% and VVTA 99.5% (we had no ground truth genomic coordinate for these, so this only tests transcript availability).

### Throughput

A local cdot JSON file containing all 549,884 RefSeq GRCh38 transcript versions (78.5 MB on disk) took 6.2 seconds to initially load, taking up 2.61 GB of memory. Once loaded, it ran at a median of 744 HGVS/s, and outperformed local UTA by a factor of 4. The remote cdot REST server (without batch requests) ran at 104 HGVS/s against public UTA’s 0.09 (1,139x faster). Using batch prefetching, cdot REST ran at 77% of the throughput of local JSON (576 HGVS/s), 6,308x faster than public UTA. For UTA, 0.56 s of ∼11.0 s per HGVS (5%) is round trip, so a closer server would be marginally faster. Even with client and cdot REST server in the same city, the round trip to the server accounts for 84% of the time (8.0 ms of 9.6 ms), so individual calls would be much slower from the other side of the world, though we estimate still ∼86x faster than the public UTA server. Batch requests require fewer network trips, so we estimate they would only be 18% slower. The public HGVS REST services ran at 0.74 (Mutalyzer) to 63 HGVS/s (ClinGen Allele Registry, one bulk request). We are using these services as a way for a user to resolve HGVS without local transcript data, but it is not a like for like comparison as they also perform validation, normalization and return other information. These services take a HGVS as a request, while cdot REST takes transcripts to resolve HGVSs locally, so there will be less than 1 request per HGVS if they share transcripts (0.77 requests per HGVS here, or a single request with prefetch). A local process resolved all 4,606,053 ClinVar pairs in 114 minutes.

### String cleaning recovers malformed real-world HGVS

We evaluated cdot’s HGVS string cleaning against our private search corpus of 37,491 HGVS-like strings entered into production search boxes on VariantGrid [22] based platforms (Shariant, variantgrid.com, RUNX1db [23], SA Pathology Clinical intranet server) by users searching for variants. Errors were typically whitespace and non-printable characters from copy-pasting from Word and PDFs, lost casing, rearranged syntax and genes and protein pasted before or after (Table 3). Those parseable by biocommons hgvs rose from 92.2% to 97.6% after cleaning (rescuing 2,050 strings, or 70% of those that failed originally, see Supplementary Table S2 for details on what could not be fixed). All parseable strings remained so after cleaning, so it introduced no new parsing errors.

**Table 3.**
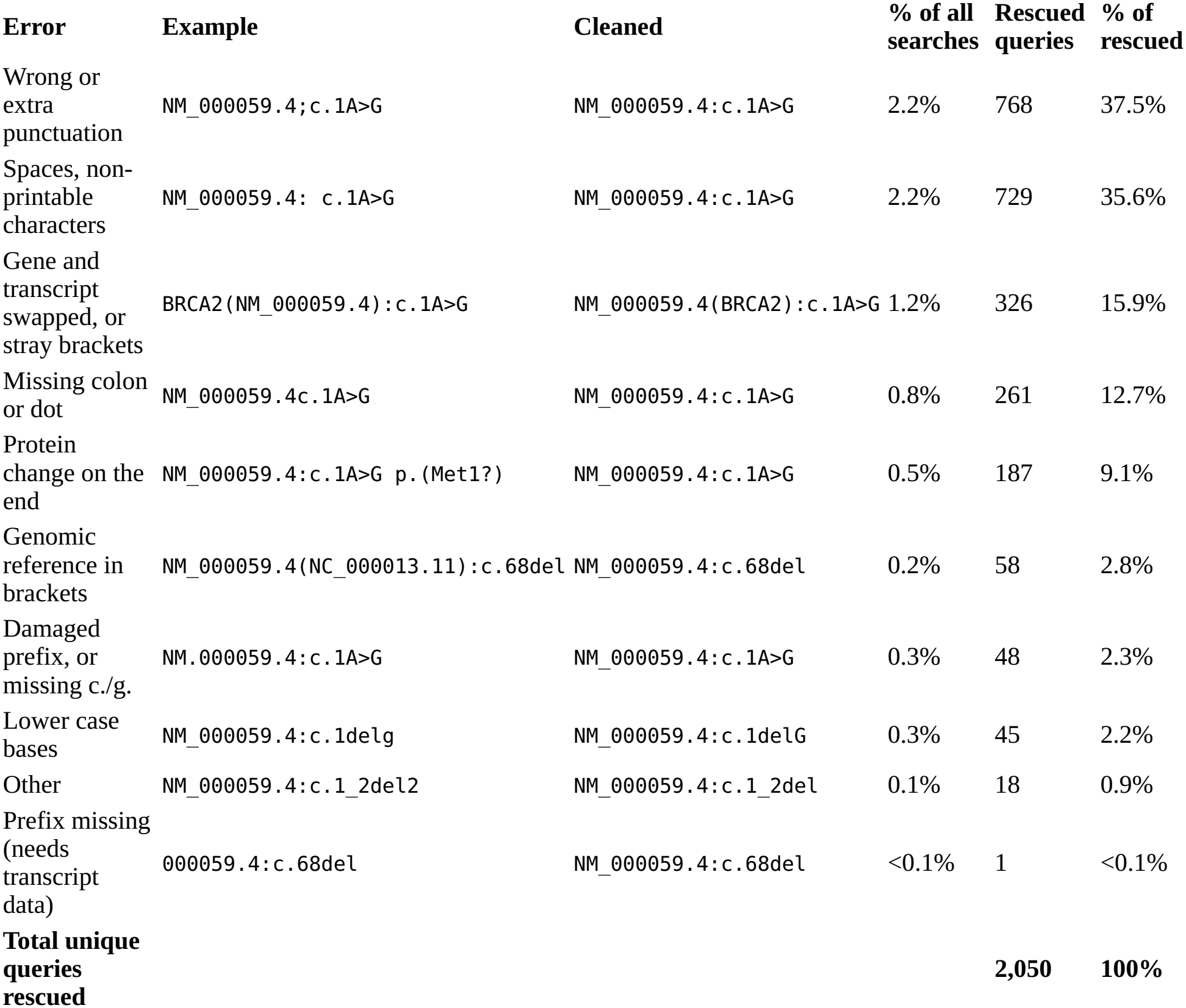
HGVS string errors detected from private search corpus (N = 37,491) by fix category (7% of searches had one or more fixes). The last 2 columns count strings that could be parsed only after cleaning. Multiple fixes can be applied, so the counts add up to more than total.

We produced a synthetic test set of invalid HGVS strings with errors weighted by our production data. In an unfair comparison to benchmark other tools using our own data set (which we tuned our own tool to fix, so it scores 100%), LOVD v1.2.2 fixed 69%. VariantValidator fixed 56% and Mutalyzer 39% (see Supplementary Table S3). None altered a valid input.

### Transcript version substitution and coordinate safety

Substituting 187,510 consecutive RefSeq transcript version pairs with no check, 5.8% moved genomic coordinates. In 170,081 Ensembl pairs, 2.4% moved. The version substitution safety check (Methods) identified all coordinates that moved, with a 1.1% false positive rate for RefSeq and 0.9% for Ensembl. Transcript structures were compared across genome builds: 98.5% of RefSeq and 99.8% of Ensembl transcript versions were identical across GRCh37, GRCh38 and T2T (Ensembl: GRCh37 and GRCh38 only), so the check is robust even when the requested transcript version was never aligned to the desired build. The check flagged 18.4% of the 12,653,488 potential ClinVar transcript version substitutions. Of the 10,329,225 that passed the check: 2 results returned no data, all others produced identical genomic coordinates after substitution.

## Discussion

Clinical high-throughput sequencing is in its second decade, and many labs have large historical data sets, with variant coordinates stored as HGVS. It is important for auditing and data sharing to be able to resolve these years later. These historical HGVS strings are almost all valid, but due to legacy transcript versions, a substantial fraction could not be resolved using UTA, the default for biocommons hgvs. cdot helps recover nearly all of them. In addition, invalid HGVS strings are circulating through labs, being copied out of reports, or typed by hand. Our private search corpus of free-text HGVS strings provides real-world examples, allowing the quantification of error types, and benchmarking our cleaning function.

Other tools exist to repair invalid HGVS strings, such as the LOVD HGVS checker. VariantValidator and Mutalyzer can also repair some errors, though they are primarily validators which report rather than fix errors. cdot’s HGVS cleaning can be used as a lightweight Python library where fixes can be pure string operations and do not require transcript data or a separate tool. Our HGVS string cleaning is tuned on our own errors but they are generated by users from multiple clinical labs [24] so should be representative of general patterns, and new fixes can be added as new errors are encountered.

Limitations include the potentially unsafe substitutions of transcript versions, and genome sequence in place of missing transcript sequence (RefSeq transcripts can differ from the genome). Version substitution is off by default, and we warn when a RefSeq transcript is known to differ from the genome (users can set this to error, and fall back to other sources with `ChainedSeqFetcher`). Performing our own alignments involves a number of choices and thresholds, and there is no way to be certain of the right answer. If users wish to only use official alignments they can pass `official_alignments_only=True` (default False - use cdot’s own alignments). It is best to only perform these unsafe operations when you can validate the output. In Shariant, variants are lifted over between builds in genomic coordinates, then we re-generate the c.HGVS in the destination build, substituting the transcript version if it is not available. We can then check if the coding position or reference base has changed, flagging potential substitution problems for manual review. Future work includes retrieving transcript sequences, flagging mismatches to the genome and raising errors on affected bases, rather than the whole transcript as we do now.

The GTF/GFF files are large, highly redundant and difficult to parse, complicated by historical changes, and differences between RefSeq and Ensembl. cdot handles this complexity and makes the data available as quick, compact and easy-to-parse JSON for others to use. While initially intended for HGVS, the JSON format is also suitable for general use in gene/transcript coordinates. Our REST server hosts API documentation and llms.txt, to make it more accessible for AI agents. We gave Claude Opus 5.5 (December 2026) the prompt “Using cdotlib.org, please provide the coordinates of GATA2 in GRCh38” and it produced the correct answer, checked against RefSeq’s site.

HGVS libraries require sources of transcript alignments, and transcript and DNA sequences, without which HGVS cannot be resolved. This was acutely felt by Ensembl transcript users. Existing solutions require large, complicated local deployments, or slow internet retrieval which is often blocked by workplace firewalls. cdot reduces local deployment to a single transcript file and a genome FASTA most labs already have, or requires no setup at all using the high-throughput internet resource (cdot REST). cdot has proven useful to the community, demonstrated by adoption by 12 projects outside our lab (GitHub search November 2026). Nine use Python data providers (including MaveDB). There are 3 Rust projects [25–27] that use the JSON data. Six of 12 projects use cdot’s Ensembl data, eg VarFish (Germany) [28], showing that cdot has already met a real need.

## Author contributions

David M Lawrence (Conceptualization, Software, Writing - original draft), Emma Tudini (Validation), James Andrews (Software), Thomas Litster (Validation), Chung Hoow Kok (Supervision), Amanda B Spurdle (Project administration, Funding acquisition, Supervision), Hamish S Scott (Project administration, Funding acquisition, Supervision). All authors reviewed and edited the manuscript.

## Acknowledgements

We thank Shariant, RUNX1db and VariantGrid users, for entering the search corpus and providing useful ideas and feedback over the years. We thank Grace Pendlebury for testing HGVS validation, search and cleaning while working on Shariant. We thank biocommons for their excellent open source software and community.

Claude Code (Anthropic) was used from March 2026 onwards to write code, tests and documentation. All code was reviewed by DML, who takes full responsibility. AI assistance was also used in literature search, paper analysis pipeline, initial drafts, and logic and grammar checks. The final manuscript was written by the authors.

## Data availability

Code is released under MIT on https://github.com/SACGF/cdot, with v0.3.0 used in the paper archived at https://doi.org/10.5281/zenodo.25705287. Data v0.2.42 is released under CC0 at https://github.com/SACGF/cdot/releases. The paper is a reproducible Snakemake build, with analysis scripts, results and synthetic error test set in the repository in the paper/ directory. ClinVar is publicly available from NCBI. The search corpus and the HGVS sent from clinical labs into Shariant are private. Aggregate counts are included in the repository.

