## Supplementary for "cdot: resolving as many real-world HGVS strings as possible"


### Supplementary Material

#### Supplementary Methods

##### Documentation

- Data sources: https://github.com/SACGF/cdot/blob/main/generate_transcript_data/cdot_transcripts.yaml
- Annotation releases merged for each build: https://github.com/SACGF/cdot/blob/main/docs/release_files.md
- cdot’s own splign alignments: https://github.com/SACGF/cdot/blob/main/docs/splign_alignments.md
- JSON format: https://github.com/SACGF/cdot/blob/main/docs/json_data_format.md
- HGVS string cleaning, gene symbol to transcript, REST prefetch: https://github.com/SACGF/cdot/blob/main/docs/advanced_usage.md
- Version substitution: https://github.com/SACGF/cdot/blob/main/docs/transcript_version_safety.md
- Data providers: https://github.com/SACGF/cdot/blob/main/docs/examples_biocommons.md
- Transcript sequences from a genome FASTA: https://github.com/SACGF/cdot/blob/main/docs/fasta_seqfetcher.md
- Scripts and pipeline for the results: https://github.com/SACGF/cdot/blob/main/paper/README.md
- Evaluation details and secondary results: https://github.com/SACGF/cdot/blob/main/paper/notes/evaluation_details.md

##### Evaluation

The estimate for geographically distant clients in results comes from the median of 20 minimal requests to each system on an open connection (GET of /capabilities for cdotlib.org and “SELECT 1” for public UTA). We swapped the 13.4 ms for 167 ms.

For the synthetic error test (Table S3) we only used HGVS strings that VariantValidator (VV) and Mutalyzer would accept before errors were added. For instance we use transcript versions the tool supports, and avoid intronic positions on RefSeq transcripts which Mutalyzer does not accept.

### Supplementary Results

#### Transcript versions cited in ClinVar submissions

Percentage of ClinVar historical pairs that resolved submitted c.HGVS to ClinVar’s genomic coordinates by tool and submission date.

| Submitted | Pairs | cdot | UTA | VVTA |
|---|---:|---:|---:|---:|
| 2008-2015 | 37,674 | 98.8% | 76.2% | 98.2% |
| 2016-2020 | 378,929 | 99.4% | 88.9% | 99.3% |
| 2021-2026 | 2,926,087 | 99.8% | 81.5% | 99.6% |

0.2% of the pairs (5,679 of 3,342,690) still didn’t match ClinVar coordinates after cleaning and version substitution. See Supplementary Table S4.

### Supplementary Tables

#### Table S1: ClinVar’s current-version transcript c.HGVS resolved via cdot

The 4,606,053 pairs are c.HGVS from the Name column from ClinVar’s variant_summary (2026-12, GRCh38 rows) and the coordinate from the VCF, joined on AlleleID. They were resolved through cdot v0.3.0, data 0.2.42 and compared as VCF coordinates.

| Outcome | Count | % |
|---|---|---|
| Resolved | 4,582,640 | 99.49 |
| Matched (cdot coordinate = ClinVar VCF) | 4,580,547 | 99.45 |
| Coordinate differs | 2,093 | 0.05 |
| Unresolved (no data) | 81 | |
| Unresolved (input not parseable / convertible) | 23,332 | |

Coordinate differences by cause (2,093 total)

| Cause | Count |
|---|---:|
| Indel normalization | 1,255 |
| SNV in transcripts with different positions (transcripts have alignment gaps, multiple loci, paralogs) | 419 |
| Transcript bases that don’t align to adjacent exons | 234 |
| Indels across 2 exons, biocommons hgvs includes intron bases | 71 |
| Ambiguous base (IUPAC) | 68 |
| Identical / Reference alt | 46 |

#### Table S2: Search HGVS classes that fail to parse after cleaning

The 888 HGVS strings in the private search corpus that could not be cleaned were assigned to one of 9 classes (and “Other”)

| Class | Queries | % | Example (synthetic) |
|---|---:|---:|---|
| No reference | 316 | 35.6 | `c.68_69delAG` |
| Truncated | 275 | 31.0 | `NM_000059.4:c.68_69` |
| Valid HGVS, unsupported by biocommons | 90 | 10.1 | `NM_000059.4:c.(67+1_68-1)_(70+1_71-1)del` |
| Concatenated | 57 | 6.4 | `NM_000059.4:c.68delAG;c.70A>G` |
| Edit syntax | 42 | 4.7 | `NM_000059.4:c.68AG>T` |
| Insertion (length only) | 40 | 4.5 | `NM_000059.4:c.68_69ins5` |
| Wrong character | 27 | 3.0 | `NM_000059.4:c.68A?G` |
| Bad accession | 26 | 2.9 | `NM_000059/4:c.68del` |
| Brackets | 5 | 0.6 | `NM_000059.4:c.[68A>G` |
| Other | 10 | 1.1 | — |

*Methods and limitations:* HGVS strings that still could not be parsed after cleaning were assigned to a single class (if there are multiple problems found, we only count the first). A script (classify_search_residual.py) was able to classify 838 and one author (DML) then classified the remaining by hand (50 total, 33 unique).

#### Table S3: Recovery of injected errors, by error type

Rows show an error class used to create synthetic data by injecting into 200 of the 1,000 public ClinVar c.HGVS strings, or fewer where given (3,419 cases in total).

Success is measured if original HGVS string is restored. `clean_hgvs()` recovered all original strings so it is not shown. LOVD top-1 is the first correction suggested by the LOVD HGVS syntax checker v1.2.2. VV and Mutalyzer were run through their public REST APIs on 2026-12-10 and 2026-12-24. Total row is for all cases (unweighted).

| Error class | Synthetic example | LOVD top-1 | VV | Mutalyzer |
|---|---|---|---|---|
| Whitespace | `NM_000059.4: c.68del` | 100% | 100% | 100% |
| Lowercased bases | `c.316g>a` | 100% | 100% | 100% |
| Trailing protein suffix | `c.68del p.Arg100Ter` | 91.5% | 0% | 0% |
| Gene wrapper with colon | `NM_000059.4:(BRCA2):c.68del` | 0% | 0% | 0% |
| Gene/transcript swapped | `BRCA2(NM_000059.4):c.68del` | 48.5% | 100% | 0% |
| Surrounding quotes | `"NM_000059.4:c.68del"` | 0% | 100% | 0% |
| Doubled colon | `NM_000059.4::c.68del` | 0% | 100% | 0% |
| Unbalanced bracket | `(NM_000059.4:c.68del` | 0% | 0% | 0% |
| Separator typo | `NM_000059.4:c,68del` | 100% | 0% | 0% |
| Doubled version dot | `NM_000059..4:c.68del` | 0% | 0% | 0% |
| Leading junk | `GRCh38.p2 NM_000059.4:c.68del` | 0% | 0% | 0% |
| Doubled kind | `NM_000059.4:c.c.68del` | 0% | 0% | 0% |
| Lowercased accession | `nm_000059.4:c.68del` | 48.0% | 100% | 52.0% |
| Redundant del/dup count (77 cases) | `c.68_69del2` | 42.9% | 42.9% | 41.6% |
| Missing accession underscore | `NM000059.4:c.68del` | 0% | 0% | 0% |
| Colon in accession prefix | `NM:_000059.4:c.68del` | 0% | 0% | 0% |
| Uppercased mutation type (142 cases) | `c.68DEL` | 100% | 100% | 0% |
| Dropped accession letter | `M_000059.4:c.68del` | 0% | 0% | 0% |
| **Total** | — | **33.7%** | **40.2%** | **15.7%** |

### Table S4: Submitted c.HGVS strings that did not match ClinVar’s provided coordinate, by cause

Identified causes for the 5,679 records (of 3,342,690 total) that still did not match ClinVar’s genomic coordinate after cdot’s cleaning and version substitution.

| Cause | n |
| --- | --- |
| No chromosome alignment | 13 |
| Different coordinate | 962 |
| Position outside the transcript or CDS | 3,279 |
| Position on a base that doesn’t align to the genome | 49 |
| Reference base differs | 77 |
| Valid HGVS, grammar unsupported by biocommons hgvs | 286 |
| Malformed HGVS | 1,013 |
